# A micro-CT atlas of adult and post-metamorphic paradise fish

**DOI:** 10.64898/2026.12.02.770309

**Authors:** Viktória Parobková, Markéta Kaiser, Nóra Szabó, Ema Horová, Mónica Folgueira, Anita Tarján-Rácz, Dávid Czimer, Ádám Miklósi, Tomáš Zikmund, Jozef Kaiser, Máté Varga

**Author notes:** Corresponding authors MV, JK. These authors contributed equally to this work (Markéta Kaiser, Nóra Szabó).

## Abstract

The paradise fish (*Macropodus opercularis*) is an air-breathing teleost with complex social behaviour and a compact genome, and it is re-emerging as a model organism for behavioural genetics and evolutionary developmental biology. Detailed anatomical references for the species are, however, lacking. Here we present a contrast-enhanced micro-computed tomography (micro-CT) atlas of the adult paradise fish, consisting of whole-body scans of three males and three females at 19 µm voxel size, together with manual segmentations of multiple structures including the main brain subdivisions, eye layers, heart, liver, stomach, intestines, swim bladder, gonads and skeletal muscle. The adult data are complemented by four post-metamorphic juvenile stages (11–20 weeks post-fertilisation) with segmented major organs. Segmented volumes are provided for all specimens, and a comparison with Nissl-stained sections illustrates that the scans also resolve fine structure of the brain. Image stacks, segmentation masks and surface models are deposited in a public repository and can serve as a reference for comparative anatomy, phenotyping of mutants and teaching.

## Background & Summary

The paradise fish is a tropical freshwater teleost of the suborder Anabantoidei. It is native to Southeast Asia, where it lives in hypoxic, densely vegetated waters such as ditches and brackish lagoons,^1^ and it is also widely kept as an ornamental fish.

Paradise fish display a rich repertoire of social behaviour, including territorial display between males and courtship, and have been the subject of ethological research programmes that established the ethogram of the species ^2–4^ and made first inroads into the genetics of behaviour.^5–7^ After the 1990s the species was used less, but recent efforts have re-established it as a model for behavioural genetics and evolutionary developmental biology: housing and breeding protocols are available,^8^ a reference genome of about 0.5 Gb has been sequenced^9,10^ and *in situ* hybridization protocols have been adopted to study gene expression in this species.^11^

Paradise fish also show a distinctive anatomical adaptation to hypoxic environments, the labyrinth organ (LO), a signature feature of anabantoid fish. The LO is a bony structure at the end of the first gill arch, covered by highly vascularised respiratory epithelium, which develops after metamorphosis and allows the use of atmospheric air in addition to gill respiration. Its emergence is accompanied by a remodelling of the vascular system.^1,12,13^

Three-dimensional (3D) anatomical atlases exist for better established teleost models such as zebrafish and medaka,^14,15^ but not for paradise fish. Whole-body micro-CT datasets of other teleosts have also been published,^16,17^ and the present data complement them with contrast-stained soft-tissue and organ segmentations of a labyrinth fish. Micro-CT of contrast-stained specimens is well suited for such resources, as it provides whole-body 3D images at histological resolution.^18^

In the current work we report the following datasets: (i) whole-body micro-CT scans of six adult paradise fish (three males and three females; standard length 34.3–45.2 mm) at 19 µm voxel size, with manual segmentation of 22 anatomical structures, including the brain subdivisions, eye layers, heart, liver, stomach, intestines, swim bladder, skeletal muscle and gonads; (ii) a series of four post-metamorphic juvenile stages (11–20 weeks post-fertilisation, standard length 8.9–19.7 mm) in which the brain, heart, liver, stomach, intestines and muscles were segmented; and (iii) a comparison of micro-CT sections with Nissl-stained sections of the brain, which illustrates the level of detail that can be recovered from the scans beyond the gross segmentation.

These datasets have not been used in previous publications. The data can be used as an anatomical reference for wild-type paradise fish, for comparison with fish carrying genetic alterations or raised under different conditions, for measurements of organ shape and volume across sex and developmental stage, for comparative teleost anatomy, as training material for automated segmentation, and for teaching.

## Methods

### Specimens

Two sets of specimens were analysed: six adult fish (three males, three females; Table 1) and four post-metamorphic juveniles of increasing age and size (Table 2). Size was measured as the maximum standard length (SL), from the most anterior part of the fish to the base of the caudal fin,^13^ because in this species caudal fin size varies considerably between individuals and does not necessarily scale with body size. The sex of adult specimens was determined by gross morphology and by the presence of the respective gonadal structures.

**Table 1.**
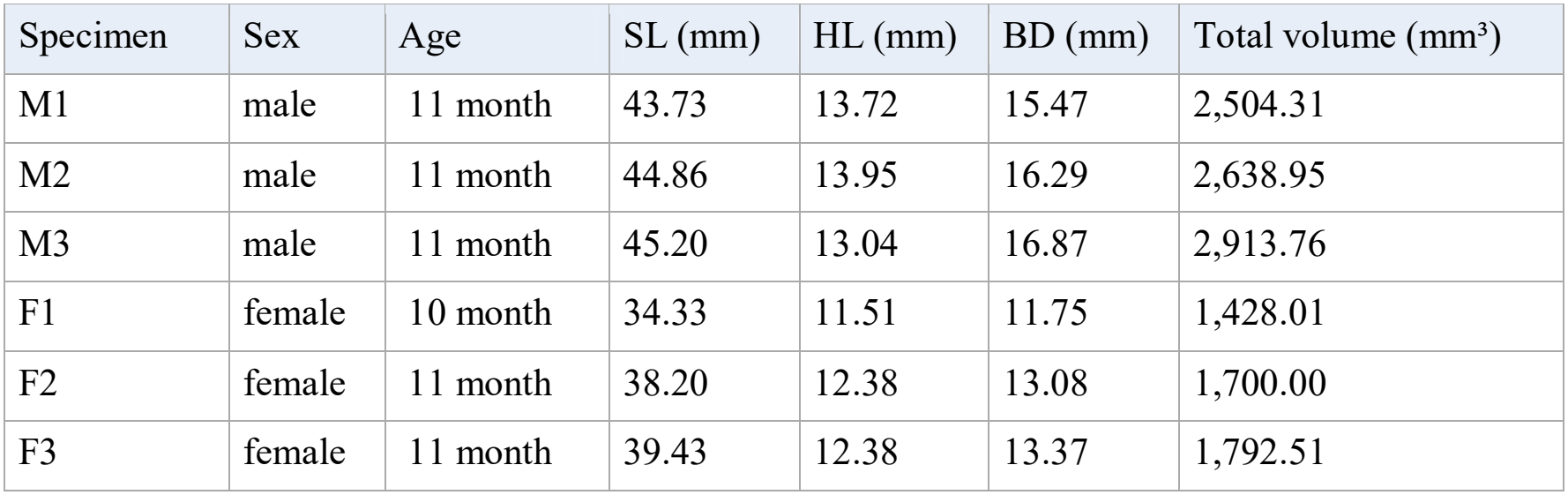
Adult specimens. SL, standard length; HL, head length; BD, body depth; total volume, volume of the whole scanned fish.

| Specimen | Sex | Age | SL (mm) | HL (mm) | BD (mm) | Total volume (mm<sup>3</sup>) |
|---|---|---|---|---|---|---|
| M1 | male | 11 month | 43.73 | 13.72 | 15.47 | 2,504.31 |
| M2 | male | 11 month | 44.86 | 13.95 | 16.29 | 2,638.95 |
| M3 | male | 11 month | 45.20 | 13.04 | 16.87 | 2,913.76 |
| F1 | female | 10 month | 34.33 | 11.51 | 11.75 | 1,428.01 |
| F2 | female | 11 month | 38.20 | 12.38 | 13.08 | 1,700.00 |
| F3 | female | 11 month | 39.43 | 12.38 | 13.37 | 1,792.51 |

**Table 2.** Juvenile specimens. Age is given in weeks post-fertilisation (wpf).

| Specimen | J1 | J2 | J3 | J4 |
|---|---|---|---|---|
| SL (mm) | 8.72 | 14.03 | 16.09 | 19.15 |
| Age (wpf) | 11 | 13 | 16 | 20 |

### Animals and ethics

Paradise fish were bred and raised in the Fish Facility of ELTE Eötvös Loránd University under laboratory conditions.^8^ Eggs were collected in glass Petri dishes containing E3 medium and kept in an incubator at 28.5°C until 4–5 days post-fertilisation. Larvae were then transferred to 3 L plastic containers (40 individuals per container). At the specified time points, selected animals were euthanized by anaesthetic overdose with tricaine (Thermo Scientific Acros, 118000500), lidocaine (Sigma, L7757) and ice.^8^ Experiments were carried out in accordance with the Hungarian Act of Animal Care and Experimentation (1998, XXVIII) and with the directive 2010/63/EU of the European Parliament and of the Council of 22 September 2010 on the protection of animals used for scientific purposes. All experimental procedures were approved by the Hungarian National Food Chain Safety Office (permit number PE/EA/406-7/2020) and the ELTE Eötvös Loránd University, Faculty of Science Animal Welfare Commission.

### Sample preparation

After the anaesthetic overdose, fish were fixed in 4% paraformaldehyde (PFA) in phosphate-buffered saline (PBS) for at least 48 h. To enhance soft-tissue contrast, the samples were stained with iodine following the protocol of Metscher,^18^ as described previously.^19–21^ Samples were dehydrated in an ethanol (EtOH) series (30%, 50%, 70%, 80%, 90%) and stained in 1% I∼2∼ (Penta, 17570-30250) in 90% methanol (MeOH; Penta, 21210-11000). Incubation times were adjusted to the specimen size (Table 3). After staining, the samples were washed in 30% ethanol and mounted in polypropylene conical tubes (0.5–15 mL) filled with 1% agarose gel (Sigma/Merck, A5304) to prevent movement.

**Table 3.** Incubation times of the staining steps. Larger samples required longer incubation.

| Specimen | 30% EtOH | 50% EtOH | 70% EtOH | 80% EtOH | 90% EtOH | 1% I2 in 90% MeOH |
|---|---|---|---|---|---|---|
| J1 | 1 h | 1 h | 1 h | 1 h | 1 h | 2.5 h |
| J2 | 2 h | 2 h | 2 h | 2 h | 2 h | 12 h |
| J3 | 2 h | 2 h | 2 h | 2 h | 2 h | 12 h |
| J4 | 12 h | 12 h | 12 h | 12 h | 12 h | 20 h (refreshed after 12 h) |
| M1-M3, F1-F3 | 12 h | 12 h | 12 h | 12 h | 12 h | 24 h (refreshed after 12 h) |

### Micro-CT scanning and reconstruction

Scans were acquired with a GE Phoenix v|tome|x L 240 laboratory system (GE Sensing & Inspection Technologies GmbH, Germany) equipped with a 180 kV/15 W nanofocus X-ray tube and a 4000 × 4000-pixel flat-panel detector with 100 µm pixel size. Scanning parameters are listed in Table 4. Tomographic reconstruction was performed in GE Phoenix datos|x 2.0 (GE Sensing & Inspection Technologies GmbH, Germany), and the reconstructed data were imported into VG Studio MAX 2026.1 for analysis and visualisation.

**Table 4.** Scanning parameters.

| Specimen | Voltage (kV) | Current (µA) | Timing (ms) | Images | Voxel size (µm) | Scan time (min) |
|---|---|---|---|---|---|---|
| J1-3 | 100 | 240 | 334 | 1100 | 10 | 40 |
| J4 | 100 | 240 | 334 | 1100 | 16 | 40 |
| M1-3 and F1-3 | 80 | 250 | 400 | 1400 | 19 | 56 |

### Segmentation

Structures were segmented manually on the reconstructed data in Avizo 7 (Thermo Fisher Scientific, Waltham, MA, USA). Segmentation was done in 2D slices in one plane through the whole volume. As the volumes contain over a thousand slices, only every *n*-th slice was segmented and the structures in between were obtained by linear interpolation; *n* was chosen according to the irregularity of the tissue (*n* = 5 for most tissues). When *n* was larger and the tissue volume varied strongly, interpolation became less successful. Because segmentation was performed in a single plane, a staircase effect was visible in the other planes, which was removed by smoothing across the whole volume. Segmentations were exported as STL surface models and imported into VG Studio MAX for further analysis and visualisation as described before.^22^

In the adult specimens the following structures were segmented: the brain and its main subdivisions, the spinal cord, the optic nerve, the eye (retina, choroid, sclera and lens), the heart (atrium and ventricle), the bulbus arteriosus, the sinus venosus, the liver, the stomach, the intestines, the swim bladder, the skeletal muscles, and the testis or the ovary (depending on the sex of the fish). The brain was subdivided into seven anatomical regions: olfactory bulbs and telencephalic lobes (both composing the telencephalon); diencephalon, including posterior tuberculum and hypothalamus, among other areas; pituitary gland; mesencephalon, including optic tectum, semicircular torus and tegmentum; cerebellum, comprising the valvula cerebelli, corpus cerebelli and caudal lobe, and medulla oblongata. The optic tracts were not included in the regional brain segmentation. This segmentation prioritises the identification of regions that are clearly distinguishable in the micro-CT datasets, allowing three-dimensional reconstruction and quantification. In juvenile specimens we segmented the nervous system, the muscles, the intestines, the stomach, the liver and the heart.

### Nissl histology

Adult fish (n=6) were euthanized by anaesthetic overdose. Fish heads were fixed in 4% paraformaldehyde for a minimum of 48 h. After washing in PBS, the brains were dissected from the skull, dehydrated in ethanol series (80%, 96%, 100%) and cleared in xylene (10 mins.). Samples were then embedded in paraffin and sections (12-14 μm) were cut using a rotary microtome. Sections were dewaxed in xylene, rehydrated in ethanol and stained with 0.1% cresyl violet. Sections were dehydrated, clarified in xylene and mounted. Images were acquired using an Olympus DP71 digital camera mounted in a Nikon Eclipse 90i bright field microscope. Image brightness and contrast were adjusted using Corel Photo-Paint and figures were assembled with Corel Draw.

### Volume measurements

Volumes of the labelled structures were calculated from the segmentation masks in VG Studio MAX. Total body volume was determined by surface determination of the stained volume, using a threshold derived from the grey-value histogram. Low-intensity voxels not captured by the automatic surface determination were subsequently added to the body volume using morphological operations: erosion/dilation for smaller regions and region growing for larger cavities such as the swim bladder. Relative volumes were defined as the volume of a structure divided by the total body volume of the same specimen (expressed in per cent).

### Data Records

The datasets are deposited in the BioImage Archive (doi: 10.6019/S-BIAD4318). The data comprise the reconstructed micro-CT volumes of all adult and juvenile specimens, surface models of the segmented structures and the metadata files. Adult specimens and the quantification of segmented adult datasets are shown in Fig. 1 and 2, data relevant to juvenile specimens is shown in Fig. 3. Surface models of one male and one female are also available as interactive 3D PDF files in the GitHub repository (https://github.com/danio-elte/2026Parobkova-Paradise_fish_uCT_atlas).

**Figure 1.**
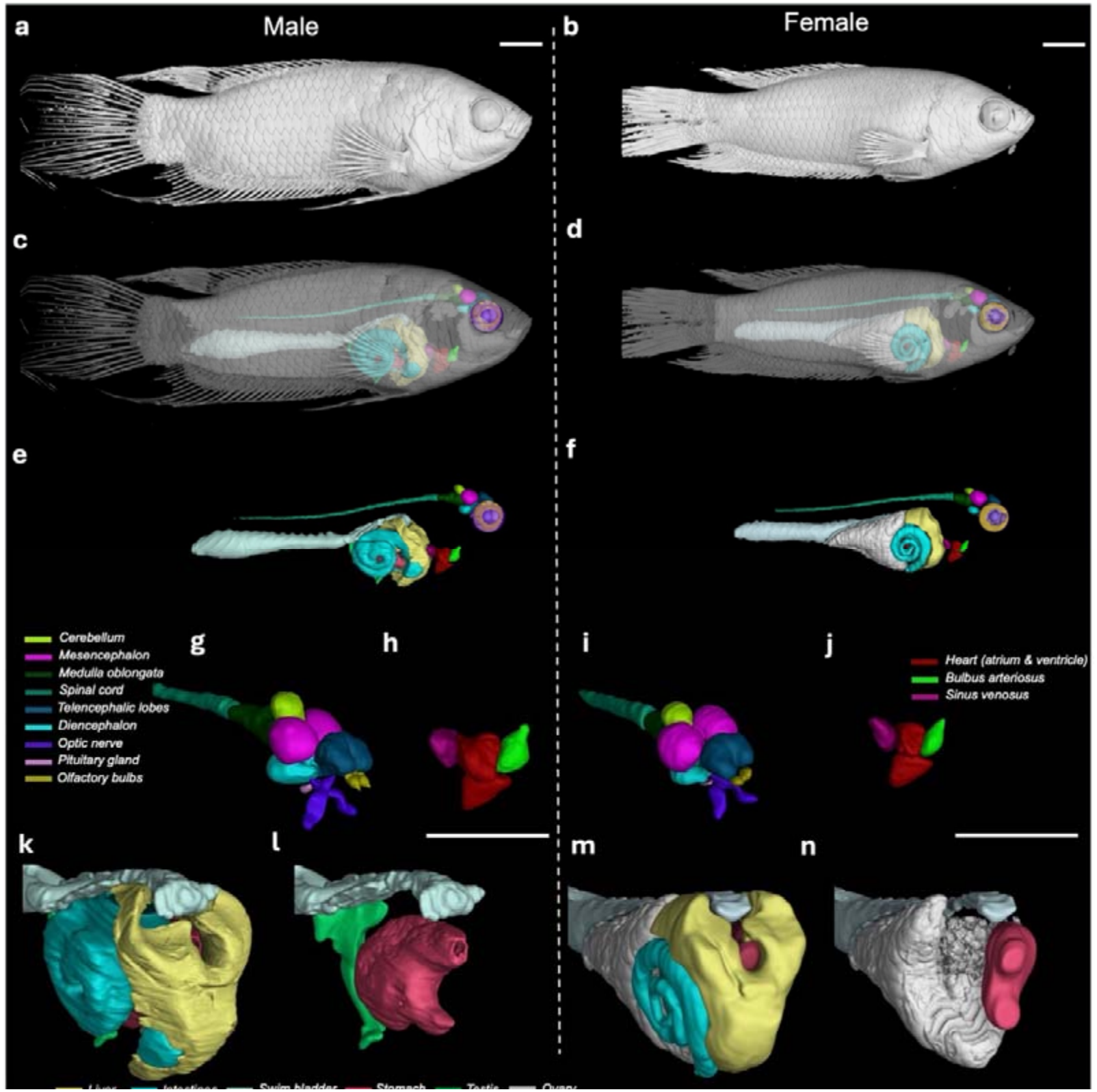
Whole-body µCT datasets of an adult male and an adult female paradise fish. (a, b) Surface renderings of the whole paradise fish, male (a) and female (b), in lateral view. (c, d) The same specimens as transparent surface renderings, showing the segmented structures inside the body. (e, f) The segmented structures alone. Panels a, c and e (male) and b, d and f (female) are shown at the same scale. Scale bars: 5 mm. (g, i) Segmentation of the nervous system, comprising the brain regions (olfactory bulbs, telencephalic lobes, diencephalon, pituitary gland, mesencephalon, cerebellum and medulla oblongata) and the spinal cord, in the male (g) and the female (i). (h, j) Segmentation of the heart, bulbus arteriosus and sinus venosus of the male (h) and the female (j) adult paradise fish. (k, m) Liver, intestines and part of the swim bladder of the male (k) and the female (m). (l, n) Stomach, testis (l) or ovary (n), and part of the swim bladder. Scale bars: 5 mm. Segmented structures are coloured according to the colour legend insets in the picture.

**Figure 2.**
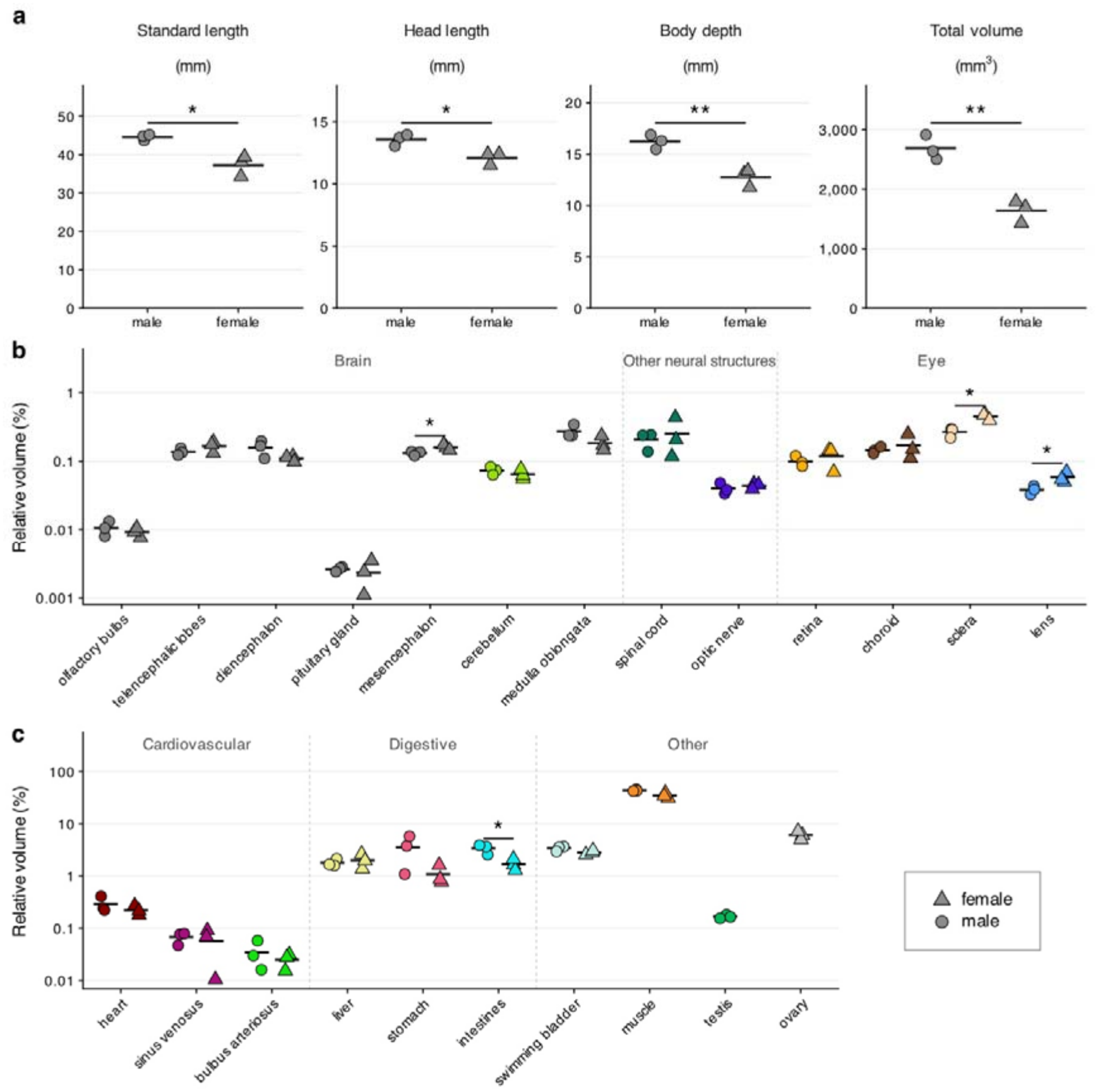
Quantification of the segmented organs in adult paradise fish. (a) Body size of the three adult males (circles) and three adult females (triangles): standard length, head length, body depth, and total body volume. Total volume was determined from the micro-CT scan independently of the organ segmentations. Males were larger than females in all four size measures (Benjamini–Hochberg-adjusted, p < 0.05) (b) Relative volumes (% of total body volume, log10 scale) of the segmented structures of the brain (telencephalic lobes, olfactory bulb, diencephalon, pituitary gland, mesencephalon, cerebellum, medulla oblongata), other neural structures (spinal cord, optic nerve) and the eye (retina, choroid, sclera, lens). (c) Relative volumes of the cardiovascular (heart [atrium and ventricle], sinus venosus, bulbus arteriosus) and digestive (liver, stomach, intestines) structures, and of the swimming bladder, muscle and the sex-specific gonads (testis, ovary; n = 3 individuals of one sex each) grouped as “Other”. Each symbol is one individual (circles, males; triangles, females) and is coloured according to the structure’s colour in the 3D segmentations. Horizontal bars indicate the group mean. Male and female values were compared with Welch’s t-test (body size: raw values; organs: log10-transformed relative volumes). Significance marks are shown only where p < 0.05: * = p < 0.05, ** = p < 0.01. Nominal differences between sexes are observed in the case of sclera, lens, intestines and mesencephalon, however none of these survive multiple-testing correction (Benjamini–Hochberg).

**Figure 3.**
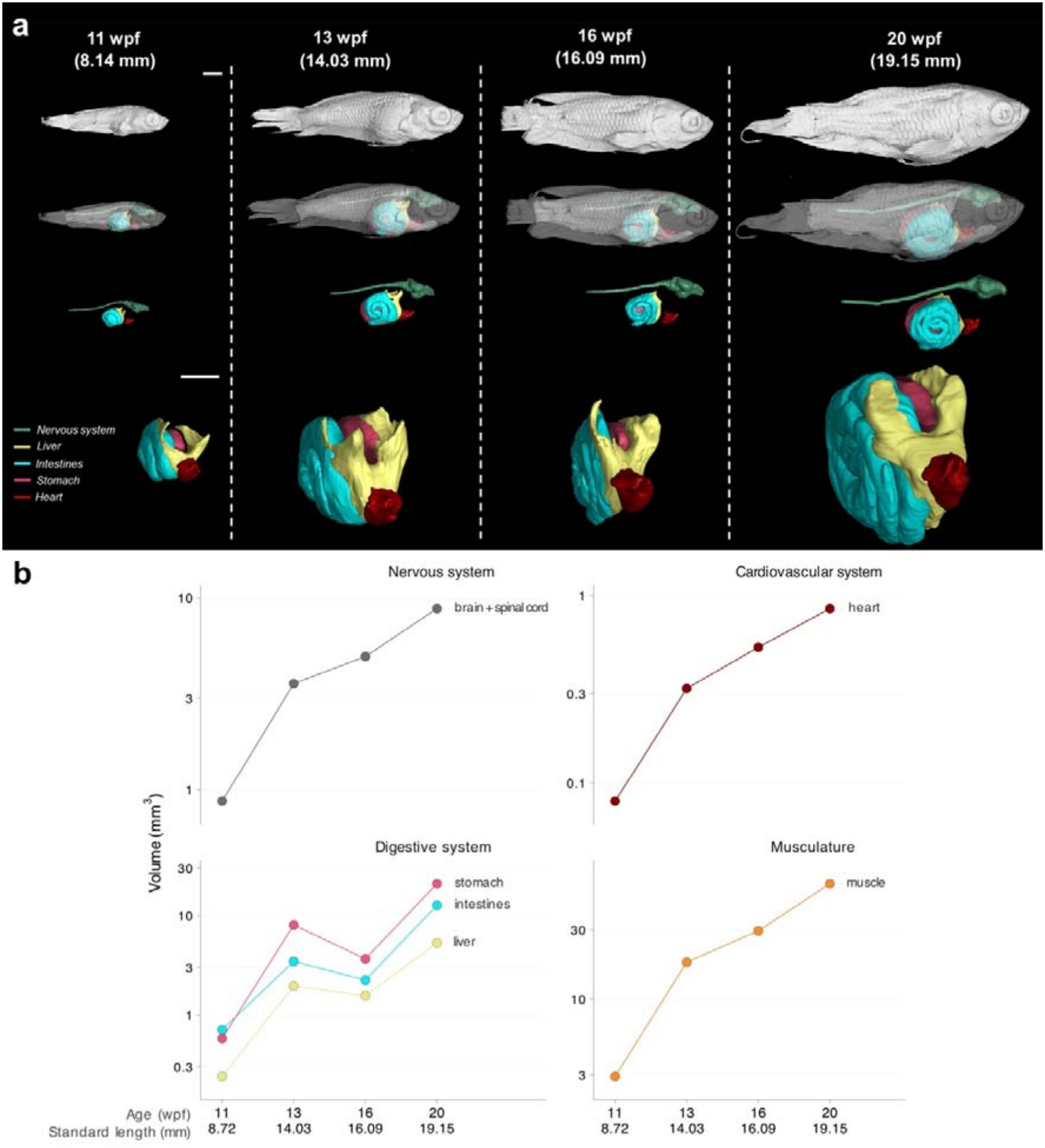
Post-metamorphic juvenile stages of the paradise fish. (a) Horizontal (lateral) views of the whole body and the 3D segmentations of one specimen at each of four stages (11, 13, 16 and 20 weeks post-fertilisation; standard length 8.14, 14.03, 16.09 and 19.15 mm). Segmented structures are coloured according to the colour code used for the adults (Fig. 1). Scale bar, 5 mm. (b) Volumes (mm³, log10 scale) of the segmented structures at the four stages, grouped by organ system (nervous, cardiovascular, digestive, and muscle). Each point represents a single specimen, and lines connect consecutive stages for visual guidance only. Nervous system volume refers to the whole brain and spinal cord.

### Technical Validation

#### Image quality and specimen preparation

Contrast-enhanced micro-CT allowed the visualisation and segmentation of distinct anatomical regions in all specimens. All specimens were prepared with the same staining procedure with size-adjusted incubation times, so shrinkage related to fixation and staining is expected to be comparable between specimens. The voxel size was 19 µm in the adult scans and 10 µm (J1–J3) and 16 µm (J4) in the juvenile scans; the larger specimens were therefore imaged at a comparatively lower resolution, which did not impair the identification of their structures as these are more developed and their contours remain clearly recognisable.

The staining improved the examination of soft tissues and allowed the creation of an atlas of specific structures, but it also reduced the contrast of bones within the surrounding tissue. Bone segmentation was therefore not attempted, and information on skeletal morphology in this dataset is limited.

#### Segmentation and quantification in adults

Segmentation was performed by expert operators using their knowledge of anatomy, and the brain segmentations were reviewed by one of the authors (M.F.) an expert in teleost neuroanatomy. To document the quantitative content of the segmentations, the volumes of all labelled structures were extracted for the six adult specimens (Fig. 2; Supplementary Table 1).

Figure 2 summarises the quantification of the segmented structures in the six adult specimens. Males were larger than females in all four body-size measures (Fig. 2a): mean standard length was 44.6 mm in males and 37.3 mm in females, mean head length 13.6 mm and 12.1 mm, and mean body depth 16.2 mm and 12.7 mm. Mean total body volume was 2,686 mm³ in males and 1,640 mm³ in females, i.e. about 1.6 times larger in males. Total body volume was determined from the scans independently of the organ segmentations and was used to express each structure as a percentage of body volume (relative volume; Fig. 2b, c; absolute volumes are given in Supplementary Table 1).

Relative volumes of the segmented structures spanned more than four orders of magnitude. Skeletal muscle was by far the largest component (mean 39.5% - males 43.9%, females 35.0% - of body volume), followed by the ovary in females (6.1%), the swim bladder (3.1%) and the digestive organs (intestines 2.5%, stomach 2.3%, liver 1.9%). The brain structures were comparatively small, with the telencephalic lobes, the mesencephalon and the diencephalon each accounting for about 0.13–0.15% of body volume, the medulla oblongata for 0.23%, and the cerebellum for 0.07%. The smallest structures were the olfactory bulb (0.010%) and the pituitary gland (0.0025%). Relative volumes of most structures were similar between the sexes. Welch’s t-tests on log-transformed relative volumes indicated nominal differences (p < 0.05, uncorrected) for four structures: the sclera (0.27% in males vs 0.45% in females) and the lens (0.038% vs 0.058%) were relatively larger in females, whereas the intestines (3.4% males vs 1.7% females) and mesencephalon (0.131% in males vs 0.159% in females) were relatively larger in males. None of these differences remained significant after Benjamini–Hochberg correction across the 21 structures compared, so they should be regarded as exploratory observations. The testis (0.17% of body volume) and the ovary (6.1%) were not compared, as each occurs in one sex only.

These measurements illustrate the content of the dataset. With three specimens per sex, the extent of the possible statistical comparisons between sexes were limited. Note that relative volumes assume that the volume of a structure scales in proportion to body volume, which might not the be always case; they should therefore be interpreted with caution when specimens of different size are compared. Comparisons as absolute volumes are also provided in Supplementary Fig. 1.

#### Post-metamorphic juvenile series

To complement the adult datasets, we also scanned four post-metamorphic juveniles of increasing age and size, one specimen per stage (11, 13, 16 and 20 weeks post-fertilisation; standard length 8.7, 14.0, 16.1 and 19.2 mm; total body volume 17.5, 77.6, 107 and 211 mm³; Table 2). These stages span the period from shortly after metamorphosis to a juvenile that is about half the standard length of the adults, and they illustrate how the same staining, scanning and segmentation workflow performs across a more than two-fold range of body size (Fig. 3a). In each specimen we segmented the nervous system as a single structure, the heart, liver, stomach, intestines and the trunk musculature. Volumes of the segmented structures were obtained from the segmentations (Fig. 3b; Supplementary Table 2). Between the youngest and the oldest specimen, standard length increased 2.2-fold and total body volume 12-fold, whereas the volumes of the segmented structures increased by roughly one order of magnitude or more: heart from 0.08 to 0.85 mm³, brain from 0.87 to 8.78 mm³, intestines from 0.71 to 12.6 mm³, liver from 0.24 to 4.99 mm³, muscle from 2.9 to 62.3 mm³ and stomach from 0.58 to 20.9 mm³.

The volumes of the brain, heart and muscle increased steadily from stage to stage. In contrast, the stomach, liver and intestines did not follow a monotonic course: all three were smaller at 16 than at 13 weeks, and the stomach in particular varied several-fold between stages. Expressed relative to total body volume (Supplementary Fig. 2), the proportion of muscle increased from 17% to 30% of the body, whereas the proportion of the brain decreased slightly from 5.0% to 4.2%, and the heart remained at about 0.4–0.5%. The relative volumes of the stomach, intestines and liver fluctuated between stages (stomach 3.3–10.3%, intestines 2.1–6.0%, liver 1.4–2.5%). Because each stage is represented by a single individual, this variation likely reflects the physiological state of the digestive tract at the time of fixation (for example filling) or individual variation across stages.

We note that plotted on a common scale (Supplementary Fig. 2), the relative volumes of the juveniles remain within a comparatively narrow range across stages relative to the differences between structures, and the proportion of muscle approaches that of the adults (31–46% of body volume; Fig. 2). In contrast, the juvenile brain and spinal cord (4.2–5.0%) and heart (0.4–0.5%) make up a larger fraction of the body than in the adults (brain subdivisions plus spinal cord 0.8–1.1%, heart 0.2–0.4%), consistent with these organs growing more slowly than the body as a whole.

As in the adults, these data illustrate the content of the dataset and are not intended for statistical inference. The juvenile series is meant to show that the protocol works across body sizes and to provide reference volumes that can be compared with the adult values (Fig. 2) once more specimens per stage become available.

#### Visualisation of fine structure in the brain

To assess whether the scans resolve structure beyond the gross segmentation, virtual micro-CT sections through the brain were compared with Nissl-stained sections at matched levels (Fig. 4). The micro-CT data allowed the visualization of several anatomical features and landmarks, including cranial nerves, fibre tracts and some brain nuclei, as illustrated by comparison with Nissl-stained sections. The overall brain morphology could be clearly visualized, including the extent and morphology of the brain ventricles and pial surface. In addition, cranial nerves and some fibre tracts (Fig. 4a-a’) could be clearly identified in the micro-CT data, even more clearly than in the Nissl-stained sections, likely due to the contrast associated with highly myelinated regions. The micro-CT images also revealed some major blood vessels (Fig. 4g-g’), which could serve as anatomical landmarks. Interestingly, the micro-CT data also allowed the identification of some brain nuclei, like glomerular nucleus (GL) (Fig. 4a-c), the habenula (Hb) in the diencephalon (Fig. 4d-f), or the central nucleus of the pallium (Dc) in the telencephalon (Fig. 4g-i).

**Figure 4.**
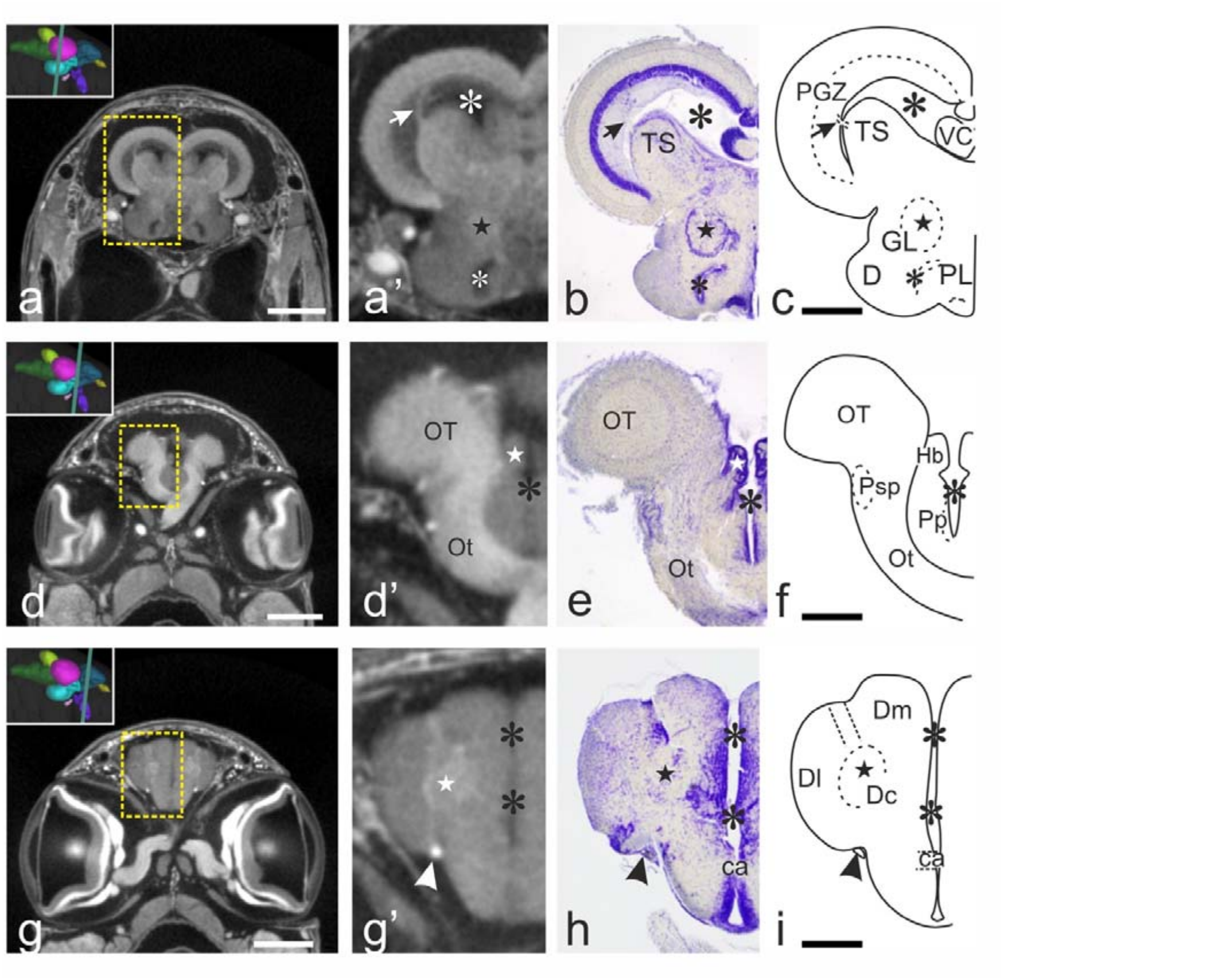
Fine structure of the brain in micro-CT and Nissl-stained sections. Virtual micro-CT sections compared with Nissl-stained sections (only half of the brain shown, b, e, h) of relevant areas at matched levels. Insets in a, d and g show the levels of the sections. a’, d’, g’: Details of the squared areas shown in a, d and g. c, f, i: schematic drawings showing anatomical features, including some brain nuclei. Note that micro-CT data allows good visualization of brain tracts and cranial nerves, sometimes more clearly than in Nissl sections, as exemplified by the tectobulbar tract (arrows in a’, b and c). Note also that a few nuclei clearly visible in Nissl sections can also be identified in micro-CT sections (stars), as for instance the glomerular nucleus (a-c), the habenula (d-f) or Dc (g-i) in the telencephalon. Arrowhead: blood vessels; Asterisks: brain ventricles. Scale bars for a, d and g: 1.5 mm. Scale bars for other panels: 1 mm. Abbreviations: ca: anterior commissure; D: diffuse nucleus of the inferior lobe; Dc: central nucleus of the pallium; Dl: lateral region of the pallium; Dm: medial region of pallium; GL: glomerular nucleus; Hb: habenula; Ot: optic tract; OT: optic tectum; PGZ: periventricular gray zone of the optic tectum; PL: posterior lobe of the hypothalamus; Pp: preoptic nucleus; Psp: parvocellular superficial pretectal nucleus; TS: semicircular torus; VC: valvula cerebelli.

#### Limitations

Several limitations should be considered when reusing the data. Bone contrast is limited by the staining (see above). Researchers primarily interested in visualising bone may therefore benefit from a two-step acquisition: an initial microCT scan of the unstained specimen, followed by staining and a second scan. This approach would provide greater detail of the bony structures while retaining the soft-tissue contrast achieved by staining. The adult cohort comprises only three specimens per sex, and the juvenile series only one specimen per stage, so the datasets cannot capture within-stage variation and the volumes reported here are descriptive and not suited for statistical inference; apparent differences between sexes or stages may reflect individual variation. The juveniles are, in addition, of undetermined sex, and in the four examined stages individual differences cannot be accounted for. The adult females were near-spawning at the time of fixation, which affects the relative volumes of the other organs. The volume of the digestive tract depends on its filling at fixation, which likely contributes to the non-monotonic volumes of the stomach, liver and intestines across the juvenile stages. Relative volumes assume that organ volume scales in proportion to body volume and should be interpreted with caution when specimens of different size are compared. The adult and juvenile datasets were also segmented at different levels of detail: the adult brain was divided into its main subdivisions, whereas the juvenile nervous system was segmented as a single structure, so the two series are not directly comparable for all structures. Finally, volumes were measured on fixed and contrast-stained tissue, and fixation and staining may cause tissue shrinkage, so the absolute values may differ from those of living animals.

### Usage Notes

#### Opening the data

The TIFF stacks can be opened with common image-analysis software (e.g. Fiji/ImageJ, 3D Slicer). The 3D surface models can be opened directly in Microsoft Paint 3D available in Windows or free software as Meshlab or Blender. For more detailed exploring and further analysis, we recommend specialized tomographic software; During our work, we used VG Studio MAX (Volume Graphics GmbH, Heidelberg, Germany) and Avizo (Thermo Fisher Scientific, Waltham, MA, USA). Other free software is available, including Drishti and Dragonfly (Object Research Systems, Inc., Montreal, QC, Canada). The voxel size of each specimen is listed in metadata/scan_parameters.csv, because it is not stored in the TIFF files. The 3D PDF files can be opened in a PDF reader that supports interactive 3D content, and the models can be used for 3D printing or in virtual-reality environments.

#### Notes specific to these data

Segmentation masks use one integer label per structure. Relative volumes (percentage of total body volume) assume proportional scaling with body size and should be interpreted with caution across specimens of different size. Volumes were measured on iodine-stained, fixed specimens and may differ from those in living animals.

#### Possible uses

The datasets can be used as an anatomical reference for wild-type paradise fish, for comparison with mutant or differently raised fish using the same label scheme, as ground-truth data for training automated segmentation, and for teaching.

## Data Availability

The micro-CT volumes, surface models and metadata described in this article are available in the BioImage Archive repository under accession number S-BIAD4318 (DOI: 10.6019/S-BIAD4318) Interactive models of one adult male and one adult female are available at the related GitHub repository: https://github.com/danio-elte/2026Parobkova-Paradise_fish_uCT_atlas. The interactive 3D PDF were created using SimLab Composer 16 v16.09 as described before.^23^

## Code Availability

Custom code was only used to analyse the segmented dataset. Software and versions: GE Phoenix datos|x 2.0, VG Studio MAX 2026.1, Avizo 7, MeshLab 2025.7. Scripts and raw data used to calculate absolute and relative volumes plotted in the figures are also available on our GitHub repository: https://github.com/danio-elte/2026Parobkova-Paradise_fish_uCT_atlas. A timestamped version of these datasets will be also uploaded to Zenodo upon the acceptance of the paper.

## Author contributions

Data analyses: V.P., N.S., E.H., M.K. Adult sample preparation D.C., N.S., A.R. Adult sample scanning: V.P., N.S. Segmentation of the adult datasets and brain segmentation scheme: E.H., M.K. Juvenile sample preparation: N.S., A.R. Histology and Fig. 4: M.F. Visualisation: V.P., M.K., M.V. Validation: T.Z., M.V. Conceived and designed the experiments: M.V., T.Z. Grant support: T.Z., M.V., Á.M., J.K. Software: T.Z., J.K. Writing of the original manuscript: V.P., N.S., M.V., M.K. Writing – review & editing: M.V., M.K., M.F.

