## Supplementary Figures for "A micro-CT atlas of adult and post-metamorphic paradise fish"

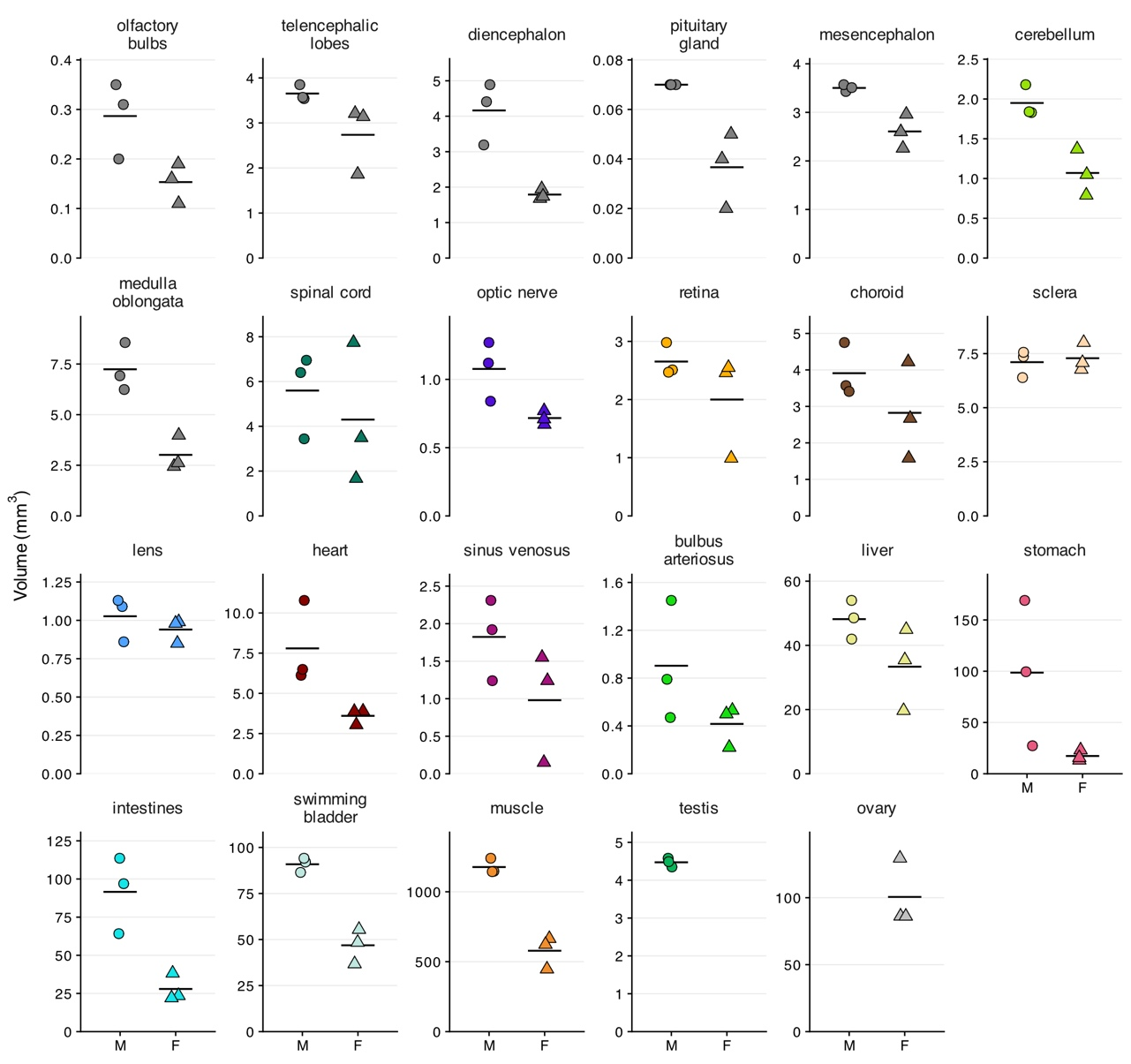

**Supplementary Figure 1:** **Absolute volumes of the segmented structures in adult paradise fish.** Volume (mm³) of each segmented structure in the three adult males (circles) and three adult females (triangles), one panel per structure. Symbols represent individual specimens and are coloured according to the segmentation colour code (Fig. 1); horizontal bars indicate group means. Y axes start at zero and differ between panels. Testis and ovary are shown for one sex only. Males were larger than females (Fig. 2a), which should be taken into account when interpreting differences in absolute volume; relative volumes are shown in Fig. 2. Values are listed in Supplementary Table 1.

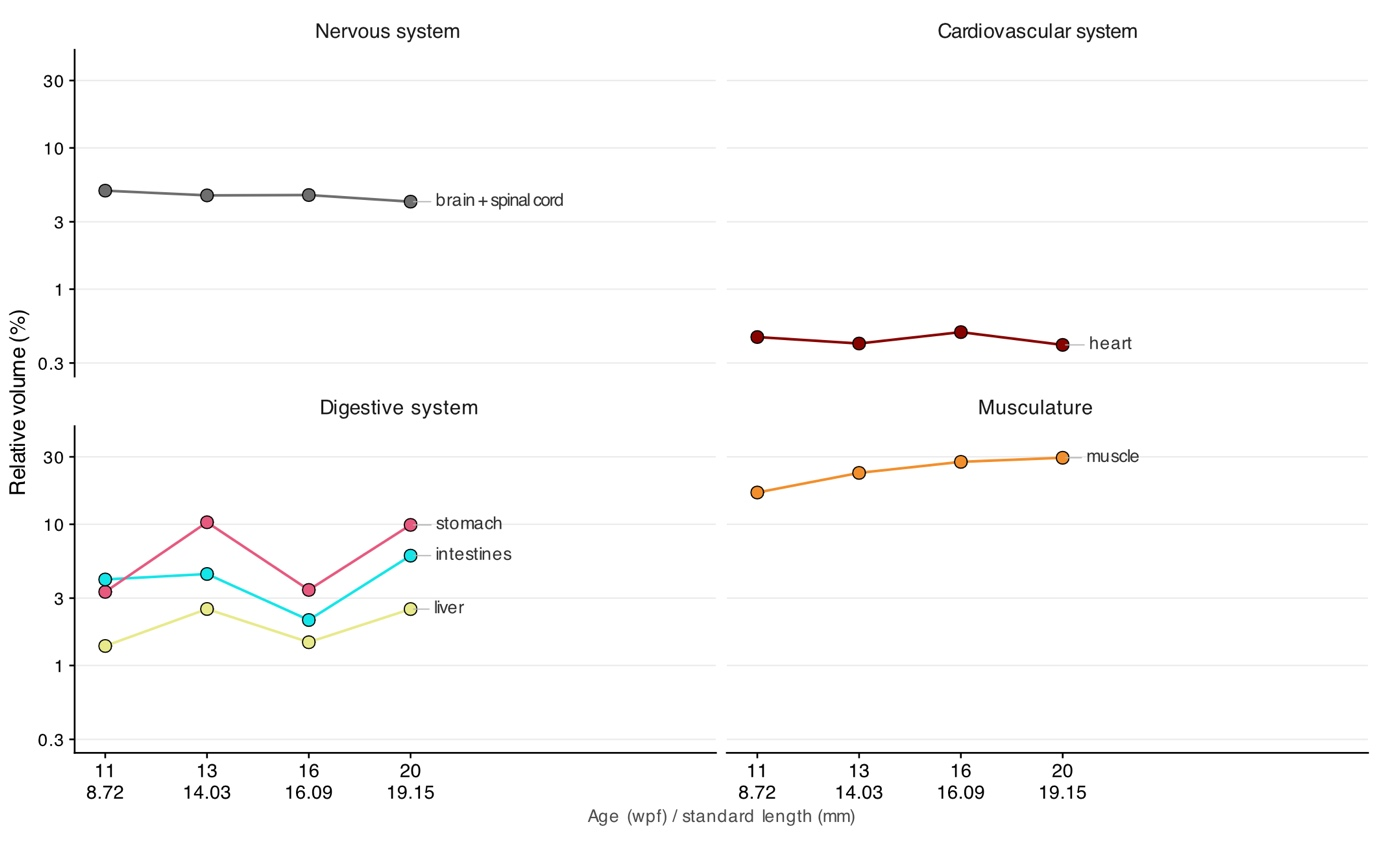

**Supplementary Figure 2. Relative volumes of the segmented structures in post-metamorphic juvenile paradise fish.** Volume of each segmented structure as a percentage of total body volume (log10 scale) in four juvenile specimens, one per stage (11, 13, 16 and 20 weeks post-fertilisation; standard length 8.72, 14.03, 16.09 and 19.15 mm). Structures are grouped by organ system (brain, cardiovascular, digestive, other), and the y axis is the same in all panels. Each point represents a single specimen, coloured according to the segmentation colour code (Fig. 1), and lines connecting consecutive stages are for visual guidance only. Note that with one specimen per stage, the data can be only descriptive, hence no statistical comparison was made. Absolute volumes are shown in Fig. 3b, and all values are listed in Supplementary Table 2.
